# Pain-evoked neural activity scales with subjective pain across individuals

**DOI:** 10.64898/2026.12.02.770772

**Authors:** Ole Goltermann, Lars Keuter, Jonathan Jeßberger, Leonard Asan, Dominika Ronceray, Ulf Baumgärtner, Christian Büchel

**Author notes:** contributed equally (Ole Goltermann, Lars Keuter).

## Abstract

Pain-evoked fMRI responses reliably track pain within individuals, but whether response magnitude provides a shared quantitative scale of subjective pain across people remains unresolved. We tested this in 101 healthy volunteers using fixed-temperature heat stimulation, sensory-matched non-painful warmth as a reference and a rating scale spanning non-painful to painful sensations. Pain intensity ratings covaried with pain-evoked BOLD responses across cortical, subcortical, brainstem and cerebellar regions. Interindividual differences in the high-temperature response also tracked pain at a lower temperature and another body site. Both the independently defined Neurologic Pain Signature and a data-driven LASSO-PCR pattern predicted pain in held-out participants, whereas corresponding associations were not observed for non-painful auditory and visual responses, arguing against a simple modality-general sensory-responsivity account. Combining neural and pre-experiment behavioural measures explained up to 48% of pain variance in held-out participants. These findings identify a shared population-level component of pain-evoked fMRI activity that scales with subjective pain across individuals.

## Introduction

Functional neuroimaging has consistently identified distributed cortical, subcortical, brainstem and cerebellar responses to noxious stimulation (Apkarian et al., 2005; Kucyi et al., 2013; Tracey, 2007; Tanasescu et al., 2016). Across studies, these responses show substantial spatial convergence and robust within-subject sensitivity to stimulus intensity (Wager et al., 2013; Duerden & Albanese, 2013; Reddan & Wager, 2018; Han et al., 2022). However, whether the same neural responses explain why some individuals experience more pain than others remains unresolved. Large-sample fMRI studies have reported weak or absent associations between interindividual pain ratings and pain-evoked responses, including established multivariate pain signatures (Hoeppli et al., 2022; Gim et al., 2024). EEG and precision-fMRI studies have shown robust within-person pain tracking, but failed to generalize across individuals (Tiemann et al., 2026; Lee et al., 2026). More recent work across six datasets (totaling N=1,046) recovered reproducible, though generally modest regional associations and suggested that samples of several hundred participants may be required for reliable whole-brain detection of between-person effects (Zhang et al., 2025). Together, these findings suggest that robust within-person pain tracking does not necessarily imply equally robust between-person scaling, which can vary substantially across studies and measurement conditions. Although often framed as a problem for biomarker development (Hoeppli et al., 2022; Zhang et al., 2024), this distinction is also central to mechanistic accounts of subjective pain.

Across biological systems, variation in molecular or neural processes can covary systematically with variation in the phenotypes they are proposed to support (Keller et al., 2007; Mainland et al., 2014; Liu et al., 2024). Such associations do not establish causality, but they provide a basic prediction of a shared quantitative mechanism: if the magnitude of a neural response constitutes a shared quantitative neural scale of subjective pain, individuals expressing more of that response should, under comparable measurement conditions, report more pain. Conversely, a reproducible failure of between-person scaling would argue against interpreting response magnitude itself as such a common scale, even if the same response sensitively tracks pain within individuals. Interindividual variation may instead reflect peripheral influences not captured by pain-evoked fMRI (Bushnell et al., 2013; Denk et al., 2014; Fillingim, 2017), arise at levels beyond current resolution (Denk et al., 2014; Tan & Kuner, 2021), or depend on high-dimensional interactions that are not recovered by existing analytical models. Importantly, this would constrain mechanistic accounts that attribute individual differences in pain and related phenomena - including analgesia, hyperalgesia, chronic pain severity and persistence - to variation in pain-related fMRI responses.

We previously proposed that weak interindividual associations may partly reflect shortcomings such as contrast-dependent BOLD estimates, rating scales anchored at pain threshold, and stimulus intensities that do not reliably evoke pain in all participants (Goltermann & Büchel, 2023). Task-evoked fMRI responses are typically quantified as contrasts between estimated condition effects, such that interindividual variability in both the target and reference conditions contributes to the resulting contrast estimate (Stark & Squire, 2001). Simulations showed that variability in the reference condition can attenuate a true association between target-condition activity and pain, and reanalysis of a published dataset recovered an association that was absent with conventional contrasts against an implicit baseline (see Fig. S1, Goltermann & Büchel, 2023). Guided by these observations, we designed a large-scale fMRI conceptual replication of earlier pain studies (Hoeppli et al., 2022) while adapting the experimental design to reduce between-participant variance unrelated to pain. A sample of 101 participants completed a jittered event-related paradigm (see Fig. 1a) and rated perceived intensity on a continuous scale spanning non-painful to painful sensations, allowing responses below the pain threshold to be quantified. Painful heat stimulation was delivered at two fixed temperatures (46 and 48 °C) to the arm and leg, enabling us to examine generalization across stimulus intensity and body site, with the 48 °C arm contrast specified a priori for the primary analyses. Inter-trial periods additionally contained non-painful thermal stimulation, which provided a sensory-matched reference condition intended to reduce between-participant variance unspecific to pain, as well as auditory and visual checkerboard stimulation, allowing us to test whether individual differences associated with pain were specific to pain-evoked responses or instead reflected a more general tendency to respond strongly to salient sensory stimulation. We then tested whether interindividual pain ratings covaried with univariate and multivariate pain-evoked responses, generalized across intensity and body site, were distinguishable from general sensory responsivity, and provided information complementary to pre-experiment calibration-based pain sensitivity. Our analyses revealed robust shared neural scaling of subjective pain across individuals, with combined behavioural and neural measures explaining up to 48% of the variance in pain in held-out participants.

**Figure 1.**
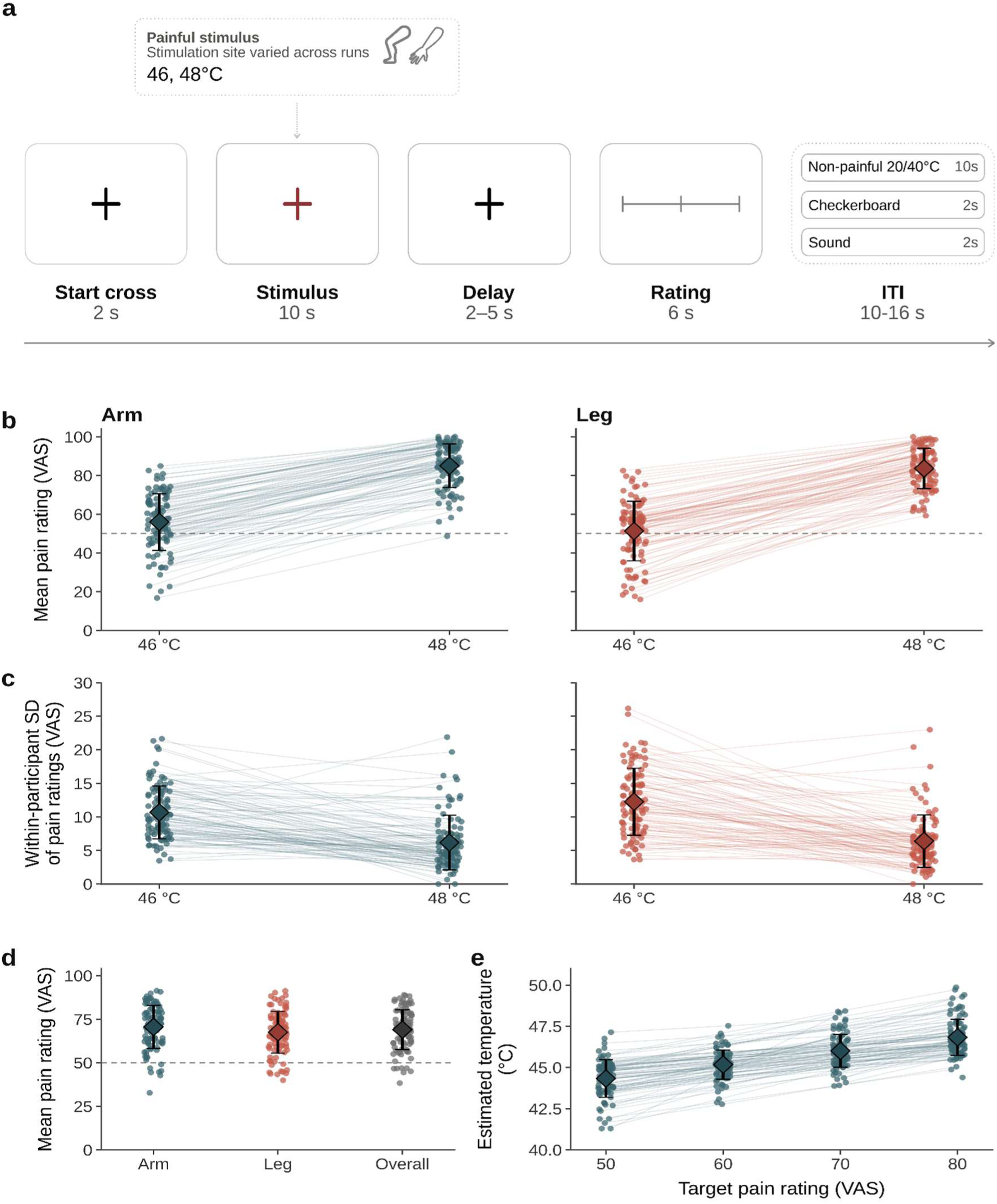
Experimental design, behavioural pain ratings, within-participant variability and calibration results. **a**, Experimental trial structure. Painful heat stimulation (46 or 48 °C; stimulation site varied across runs) was preceded by a 2-s fixation period and applied for 10 s, followed by a jittered delay of 2–5 s and a 6-s rating period. Intertrial intervals lasted 10–16 s and contained non-painful thermal stimulation (20 or 40 °C; 10 s), visual checkerboard stimulation (2 s) or auditory stimulation (2 s). **b**, Mean pain ratings during 46 °C and 48 °C stimulation of the arm and leg (n = 101 participants). Condition means ± s.d. were 56.72 ± 13.88 for 46 °C arm, 85.81 ± 10.30 for 48 °C arm, 51.99 ± 15.02 for 46 °C leg and 84.12 ± 10.07 for 48 °C leg. Ratings were higher at 48 °C than at 46 °C at both sites (paired t-tests: arm, mean difference = 29.09 VAS points, *t*(100) = 34.01, *p* = 8.98 × 10⁻⁵⁷; leg, mean difference = 32.13 VAS points, *t*(100) = 29.52, *p* = 3.54 × 10⁻⁵¹). Each point represents one participant, and lines connect ratings from the same participant across temperatures. **c**, Within-participant variability in pain ratings, quantified as the s.d. across 12 trials for each temperature and body site. Points represent participants, and lines connect values from the same participant across temperatures. **d**, Participant-level mean pain ratings averaged across temperatures for the arm and leg, and across all four temperature-by-site conditions. **e**, Temperatures estimated during the pre-scan calibration procedure to correspond to target ratings of 50, 60, 70 and 80. In **b-e**, diamonds indicate the group mean and error bars indicate ± 1 s.d. Dashed horizontal lines in **b** and **d** mark the pain threshold at a rating of 50. Blue denotes arm stimulation, red denotes leg stimulation and grey denotes the overall mean.

## Results

### Pain ratings vary across participants and increase with stimulus intensity

Mean pain ratings were higher during 48 °C than 46 °C stimulation at both the arm and leg, with substantial interindividual variation at each temperature (Fig. 1b). Ratings during 46 °C stimulation spanned values below and above the pain threshold (visual analog scale [VAS] 50), whereas all but one participant rated 48 °C stimulation above threshold. Mean ratings averaged across temperatures were comparable across the arm and leg and remained above threshold overall (Fig. 1d). Trial-to-trial variability also differed systematically with stimulus intensity: within-participant variability was lower at 48 °C than at 46 °C at both body sites, although substantial interindividual differences remained (Fig. 1c). Before scanning, individualized calibration revealed substantial interindividual variation in the temperatures required to evoke the same target pain ratings of 50, 60, 70 and 80 (Fig. 1e). Thus, the paradigm produced distinct levels of perceived pain with substantial between-participant variation in pain sensitivity.

### BOLD responses to painful heat scale with pain across individuals in distributed regions implicated in nociceptive processing

We first examined whether interindividual variation in subjective pain was reflected in the magnitude of pain-evoked BOLD responses. Across 101 participants, mean pain ratings during 48 °C arm stimulation were associated with the evoked BOLD responses relative to sensory-matched 40 °C warmth across widespread cortical, subcortical, brainstem and cerebellar regions (20,174 voxels surviving two-sided permutation-based whole-brain voxelwise family-wise error (FWE) correction at *P* <.05; 10,000 permutations; |*z*| ≥ 5.02; Fig. 2). Associations were predominantly positive, comprising 20,142 of the 20,174 significant voxels. The peak positive associations within the cortex, brainstem, cerebellum and subcortex were observed in the right anterior midcingulate cortex (aMCC; MNI *x*=6, *y*=13, *z*=34; Spearman’s *ρ*=.59), right dorsal midbrain (*x*=6, *y*=-30, *z*=-12; Spearman’s *ρ*=.66), left cerebellar lobule V (*x*=-12, *y*=-48, *z*=-14; Spearman’s *ρ*=.63) and right thalamus (*x*=9, *y*=-21, *z*=-4; Spearman’s *ρ*=.62). Thus, individuals reporting greater pain showed broadly greater pain-evoked BOLD responses across distributed brain systems. Additionally, 32 voxels showed negative associations, localized to bilateral medial superior frontal gyrus within frontopolar cortex (right: MNI *x*=12, *y*=66, *z*=6, Spearman’s *ρ*=-.51; left: *x*=-18, *y*=63, *z*=9, Spearman’s *ρ*=-.50), where greater pain was associated with smaller BOLD responses.

**Figure 2.**
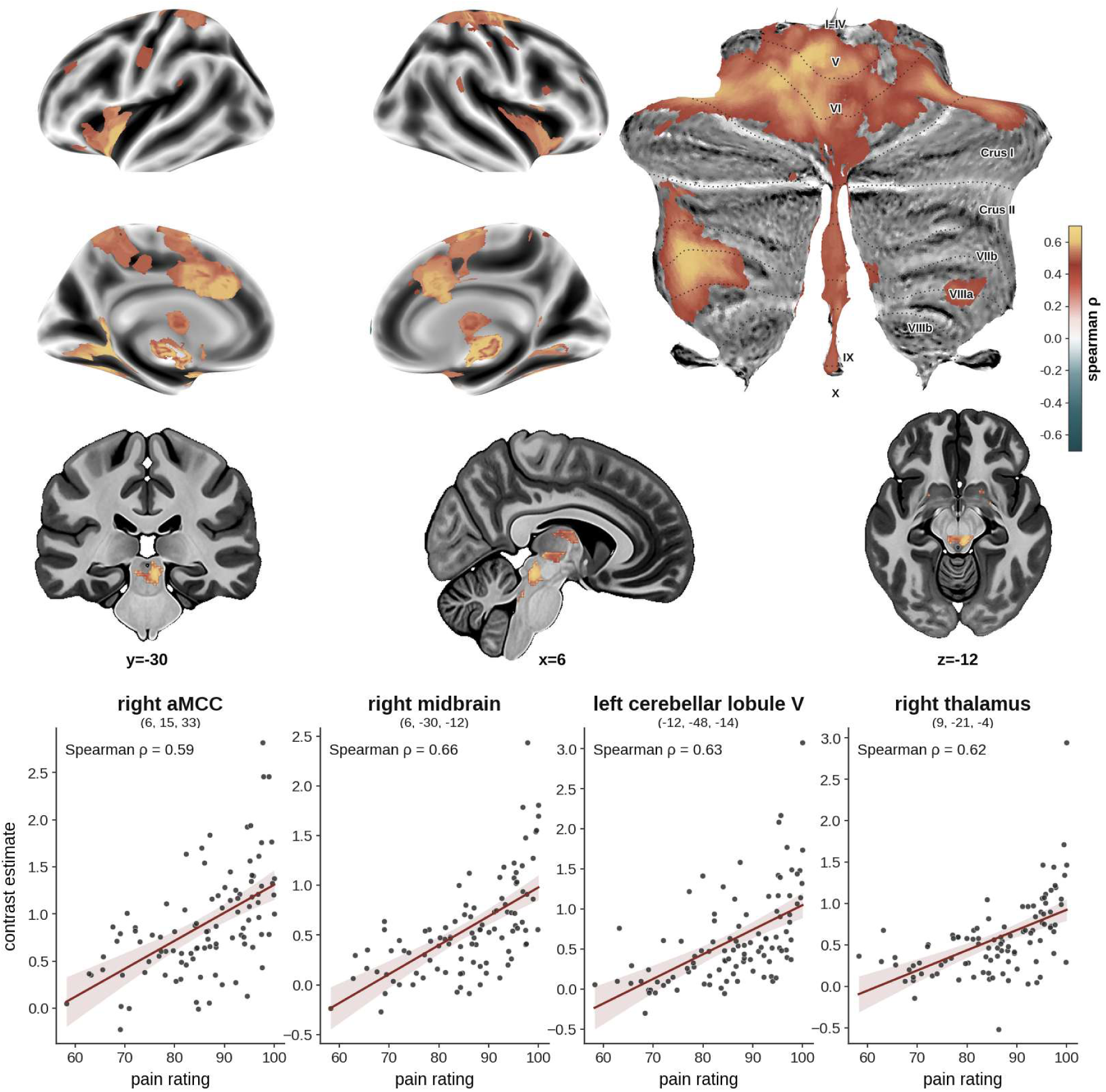
Whole-brain voxelwise Spearman correlations between mean pain ratings during 48 °C arm stimulation and the BOLD contrast estimates relative to 40 °C warmth across 101 participants. Maps show voxels surviving two-sided permutation-based whole-brain voxelwise family-wise error correction at *P*_FWE_ <.05 using 10,000 permutations (|z| ≥ 5.02). Colour indicates the Spearman correlation coefficient. Scatterplots illustrate associations at coordinates in the right anterior midcingulate cortex (aMCC; MNI 6, 13, 34), right dorsal midbrain (6,-30,-12), left cerebellar lobule V (-12,-48,-14) and right thalamus (9,-21,-4). Each point represents one participant. Lines show least-squares fits and shaded areas indicate 95% confidence intervals.

To determine whether these associations localized to regions generally responsive to noxious heat, we quantified their overlap with an in-sample second-level activation map and an independent out-of-sample response map. In the present sample, 20,111 of the 20,174 voxels showing significant associations (99.7%) also exhibited a significant group-level BOLD response to 48 °C stimulation. In the out-of-sample map, 16,068 of the associated voxels (79.7%) overlapped with regions responsive to high-heat stimulation. The out-of-sample map was derived from the independent study that previously reported no interindividual association between pain-evoked fMRI responses and pain ratings (Hoeppli et al., 2022).

We next examined whether this pattern was reproduced for the other stimulus conditions. For 48 °C stimulation of the leg relative to sensory-matched 40 °C warmth, pain ratings were associated with contrast estimates across 4,136 voxels surviving two-sided permutation-based whole-brain voxel-wise family-wise error correction (*P*_FWE_ <.05; 10,000 permutations; |z| ≥ 4.98), forming a distributed pattern similar to that observed for 48 °C arm stimulation (see Fig. S2).

The corresponding 46 °C contrasts did not produce similarly widespread FWE-significant associations: no voxels survived correction for 46 °C arm stimulation relative to 40 °C warmth, whereas 18 voxels survived for 46 °C leg stimulation (|z| ≥ 5.04 and 5.03, respectively). Importantly, 46 °C stimulation was not consistently perceived as painful, with mean ratings below the pain threshold in 35.6% of participants for the arm and 38.6% for the leg, whereas all but one participant rated 48 °C stimulation as painful. At the uncorrected threshold of |*z*| ≥ 3.1, however, both 46 °C conditions showed distributed associations with a spatial distribution similar to the 48 °C effects (6,232 voxels for the arm and 5,022 voxels for the leg; spatial Pearson correlations with the 48 °C arm map: *r* =.55 for 46 °C arm and *r* =.45 for 46 °C leg; see Fig. S2). Thus, condition-specific associations between neural responses and pain ratings were strongest when stimulation was consistently painful across participants, whereas lower-intensity stimulation produced weaker but spatially similar associations.

### Interindividual BOLD associations generalize across stimulus intensity and body site

We next asked whether interindividual differences in the BOLD response to 48 °C arm stimulation also tracked pain reported under other stimulus conditions. Using the same 48 °C arm contrast estimates, we performed separate whole-brain analyses with pain ratings from 48 °C arm, 48 °C leg, 46 °C arm and 46 °C leg stimulation. Significant associations were observed for all four rating measures (48 °C arm, 20,174 voxels; 48 °C leg, 4,585 voxels; 46 °C arm, 17,563 voxels; 46 °C leg, 3,572 voxels; voxelwise *P*_FWE_<.05, two-sided; 10,000 permutations; analysis-specific ∣z∣ thresholds, 5.016–5.034; Fig. 3a), forming distributed cortical, subcortical, brainstem and cerebellar patterns. Across the four analyses, 26,794 unique voxels were associated with at least one pain measure. Of these, 14,557 (54.3%) were significant in at least two analyses, including 3,457 voxels significant in three and 543 significant in all four (Fig. 3b). The right aMCC, right dorsal midbrain, left cerebellar lobule V and right thalamus highlighted above each contained voxels significant across all four rating analyses, providing representative examples of this cross-condition consistency (a full list of regions showing significant associations in all four conditions is provided in Table S1). At the multivariate level, Neurologic Pain Signature (NPS) expression during 48 °C arm stimulation was also strongly associated with mean pain across all four conditions (n=101, Spearman’s *ρ*=.63, *P*=1.02×10^-12^; linear *R^2^*=.393; Fig. 3c). Thus, interindividual variation in the neural response measured during 48 °C arm stimulation was related not only to pain reported during that condition, but also to pain experienced at a lower temperature, at another body site and to participants’ mean pain across the experiment.

**Figure 3.**
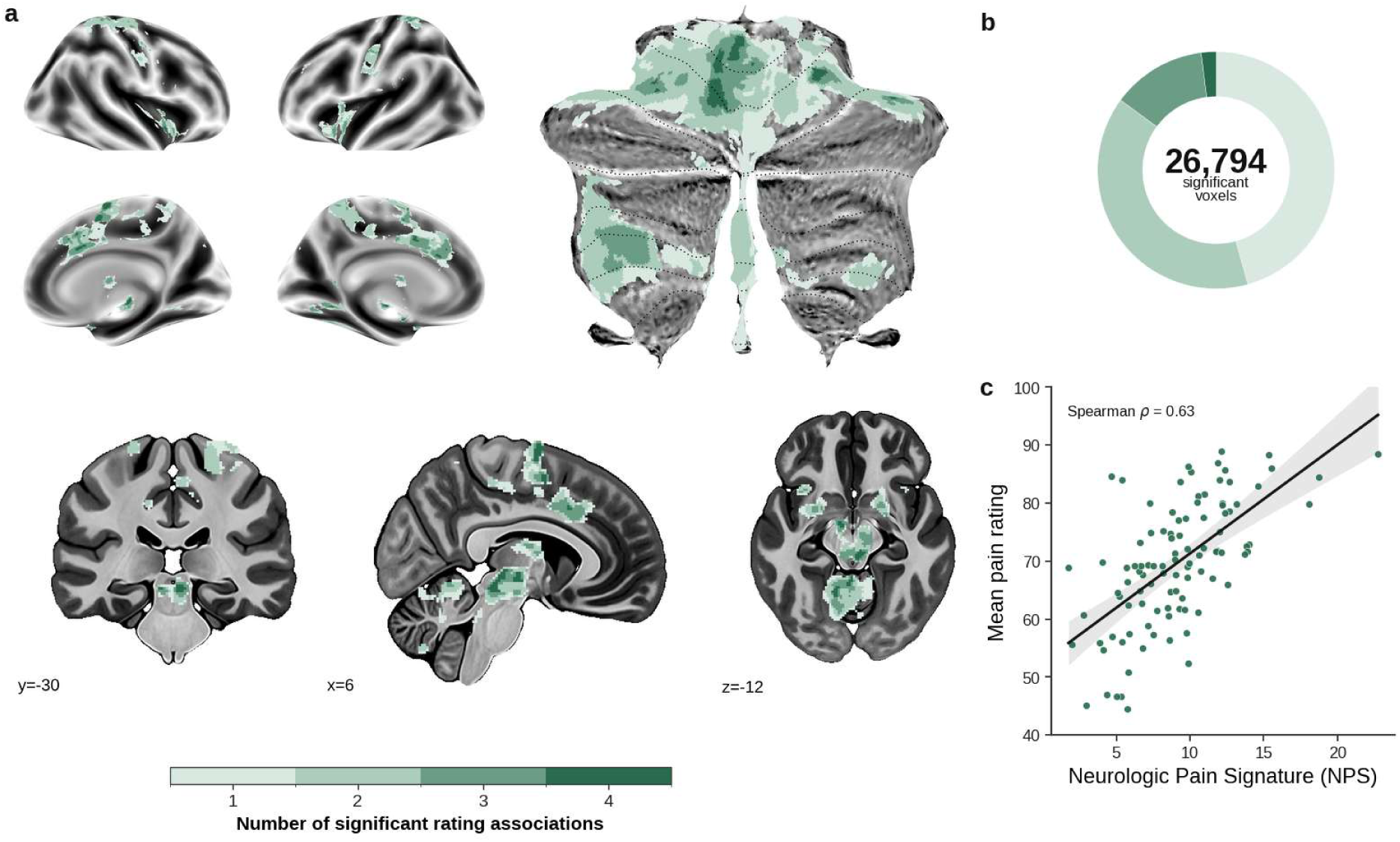
Associations between fMRI responses and pain ratings generalize across stimulus intensity and body site. **a**, Spatial overlap of voxelwise associations between the BOLD response to 48 °C arm stimulation relative to sensory-matched 40 °C warmth and pain ratings obtained during 48 °C arm, 48 °C leg, 46 °C arm and 46 °C leg stimulation. Colours indicate the number of rating measures showing a significant association at each voxel, irrespective of association direction. Maps were thresholded using two-sided permutation-based whole-brain voxelwise family-wise error correction at *P*_FWE_ <.05 with 10,000 permutations. Analysis-specific absolute z thresholds ranged from 5.016 to 5.034. Cortical surface projections, a cerebellar flat map and orthogonal slices at MNI x = 6, y =-30 and z =-12 are shown. **b**, Distribution of overlap across the 26,794 voxels showing a significant association with at least one rating measure. Of these, 12,237 voxels were significant for one rating measure, 10,557 for two, 3,457 for three and 543 for all four. **c**, Association between Neurologic Pain Signature expression for the 48 °C arm relative to 40 °C warmth contrast and each participant’s mean pain rating across the four stimulus conditions. n = 101 participants; Spearman’s *ρ*=.63, *P*=1.02 × 10^-12^; linear model *R^2^* =.393, slope = 1.87 ± 0.23 s.e.m., t(99) = 8.01, *P*=2.31 × 10^-12^. Each point represents one participant. The line shows the ordinary least-squares fit and the shaded area indicates the 95% confidence interval.

### Multivariate pain signatures predict interindividual pain and show convergent expression

To determine whether multivariate pain-related responses predicted interindividual differences in pain in held-out participants, we evaluated both the externally defined Neurologic Pain Signature (NPS) and a data-driven LASSO-PCR model. NPS expression from the 48 °C arm contrast predicted 48 °C arm pain ratings under cross-validation (Spearman’s *ρ*=.60, CV *R^2^*=.30; Fig. 4). A LASSO-PCR model trained on the same contrast achieved comparable out-of-sample performance under repeated nested cross-validation (Spearman’s *ρ*=.63, CV *R^2^*=.31). Thus, interindividual differences in pain could be predicted from pain-evoked multivariate activity both by an independently defined pain signature and by a pattern learned from the present sample.

**Fig. 4.**
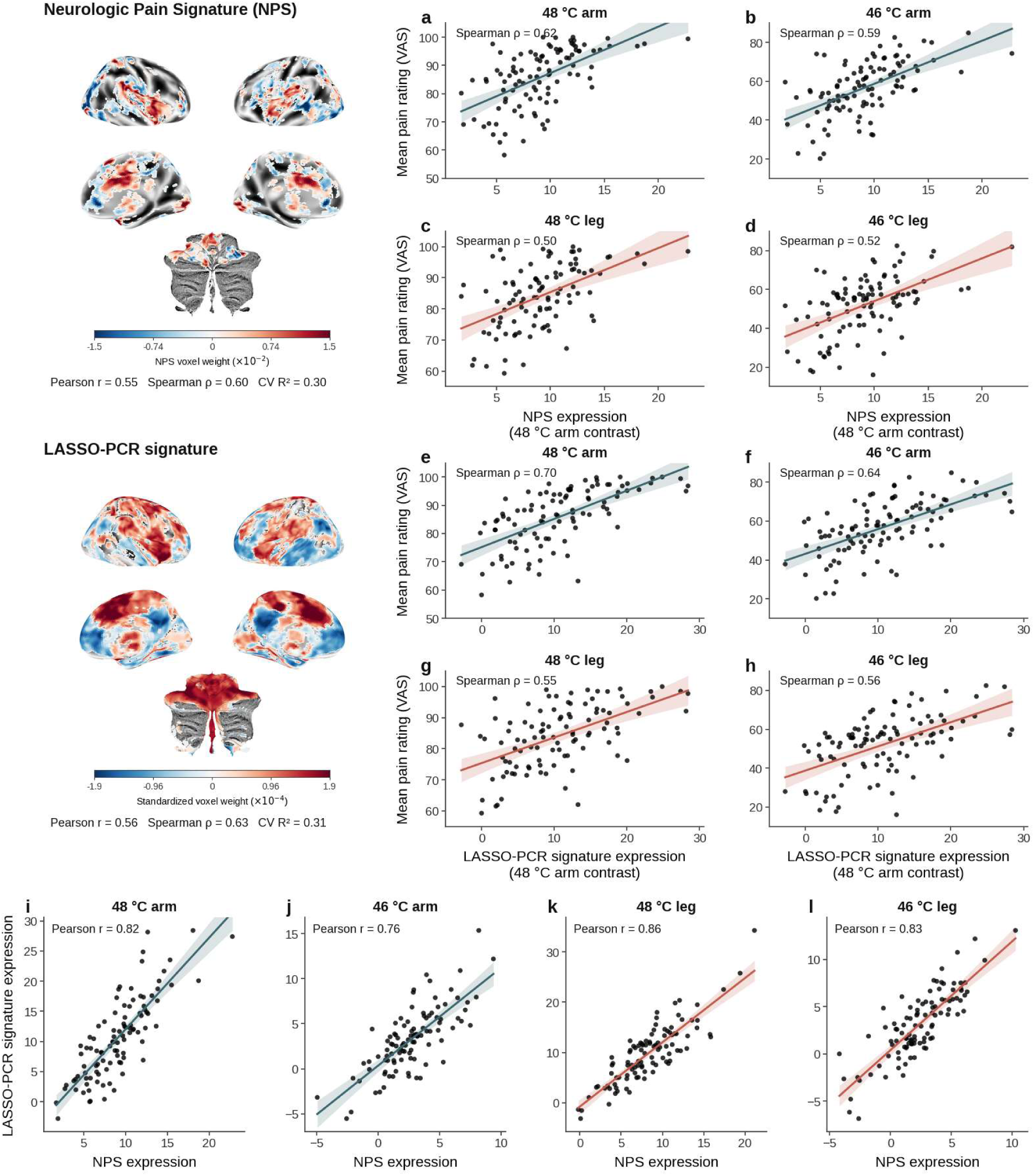
Multivariate pain signatures predict interindividual pain and generalize across stimulus intensity and body site. Left, spatial weight maps for the externally defined Neurologic Pain Signature (NPS; top) and the data-driven LASSO-PCR signature trained on the 48 °C arm versus 40 °C warmth contrast (bottom). Cross-validated prediction performance for 48 °C arm pain is shown below each map. NPS expression predicted pain in held-out participants using the same repeated outer folds as the LASSO-PCR analysis with foldwise linear calibration of NPS expression to pain ratings (Pearson *r*=.55, Spearman’s *ρ*=.60, CV *R^2^*=.30). LASSO-PCR achieved comparable performance under repeated nested cross-validation (*r*=.56, *ρ*=.63, CV *R^2^*=.31). **a–d,** Full-sample associations between NPS expression measured from the 48 °C arm contrast in all panels and pain ratings during 48 °C arm, 46 °C arm, 48 °C leg and 46 °C leg stimulation, respectively (*ρ*=.50-.62). **e–h**, Corresponding associations for expression of the 48 °C arm-derived LASSO-PCR signature, again using the 48 °C arm contrast in all panels (*ρ*=.55-.70). These panels assess cross-condition generalization within the same participant sample and are therefore descriptive full-sample associations rather than independent out-of-sample prediction tests. **i–l**, Correspondence between NPS and LASSO-PCR pattern expression within each heat condition, using the corresponding neural contrast for that condition (Pearson *r*=.76-.86). Each point represents one participant (*n*=101); lines show ordinary least-squares fits and shaded bands indicate 95% confidence intervals. Red and blue weight-map values indicate positive and negative voxel weights, respectively.

Next, we tested whether the same neural responses also tracked pain reported under different experimental conditions. Using NPS expressions from the 48 °C arm contrast as the neural measure in all analyses, we tested its association with pain ratings across all four combinations of stimulus intensity and body site. NPS expression was associated with pain ratings across all four conditions (Spearman’s *ρ*=.50–.62, all *P*<10^-7^; Fig. 4a–d). Expression of the 48 °C arm-derived LASSO-PCR pattern showed similarly robust associations across all four pain measures (*ρ*=.55-.70, all *P*<4×10^-9^; Fig. 4e–h). These analyses were performed within the same participant sample and therefore demonstrate cross-condition generalization of between-person associations rather than independent out-of-sample prediction. Nevertheless, they show that individual differences in multivariate activity measured during one stimulus condition were related to pain experienced at both another stimulus intensity and another body site.

Complementary analyses using the corresponding neural contrast for each behavioural condition yielded the same qualitative pattern. However, associations were particularly attenuated for the 46 °C conditions, in which pain ratings were lower and spanned non-painful and painful sensations: for NPS, *ρ*=.35 (*P* = 3.34×10^-4^) for 46 °C arm and *ρ*=.27 (*P*=.0073) for 46 °C leg, compared with *ρ*=.59 (P=7.36×10^-11^) and .52 (*P* = 3.13×10^-8^), respectively, when expression of the 48 °C arm contrast was used; for LASSO-PCR, the corresponding values were *ρ*=.39 and .34, compared with ρ=.64 and .56. Despite their different derivation and spatial weight maps, NPS and LASSO-PCR expression were strongly correlated across participants within every heat condition (Pearson *r*=.76–.86, all *P*<5×10^-20^; Fig. 4i–l), corresponding to 57-73% shared linear variance. Together, these findings show that an externally defined pain signature and a data-driven multivariate model yielded convergent measures of interindividual pain-related activity: both supported prediction of pain in held-out participants and captured between-person differences in pain that generalized across stimulus intensity and body site.

### Interindividual variation associated with pain is distinct from general sensory responsivity

Pain-related brain responses are not exclusive to nociceptive stimulation: previous multisensory work has shown that substantial components of the distributed response conventionally associated with pain can also be elicited by other salient stimuli (Mouraux et al., 2011), raising the possibility that the relationships between pain ratings and heat-evoked responses observed above reflect a broader tendency for some individuals to respond strongly to salient sensory events. To examine this possibility, we quantified expression of the NPS and the 48 °C arm-derived LASSO-PCR pattern during the four heat conditions and during non-painful auditory and visual checkerboard stimulation in the same 101 participants (Fig. 5). Pattern expression varied substantially across participants during both sound and checkerboard stimulation, but mean expression was high for sound and near zero for checkerboard. Mean NPS expression during sound was 23.37±10.66, compared with 9.11±3.61 during 48 °C arm and 8.32±3.91 during 48 °C leg stimulation, whereas mean expression during checkerboard stimulation was -0.27±7.85 (Fig. 5c). The LASSO-PCR pattern showed a similar profile, with mean expression of 8.08±10.50 during sound, 10.64±6.71 during 48 °C arm and 9.87±5.84 during 48 °C leg stimulation, and -0.59±8.67 during checkerboard stimulation (Fig. 5f). Thus, substantial expressions of these pain-related patterns could occur during non-painful stimulation, particularly for sound.

**Fig. 5.**
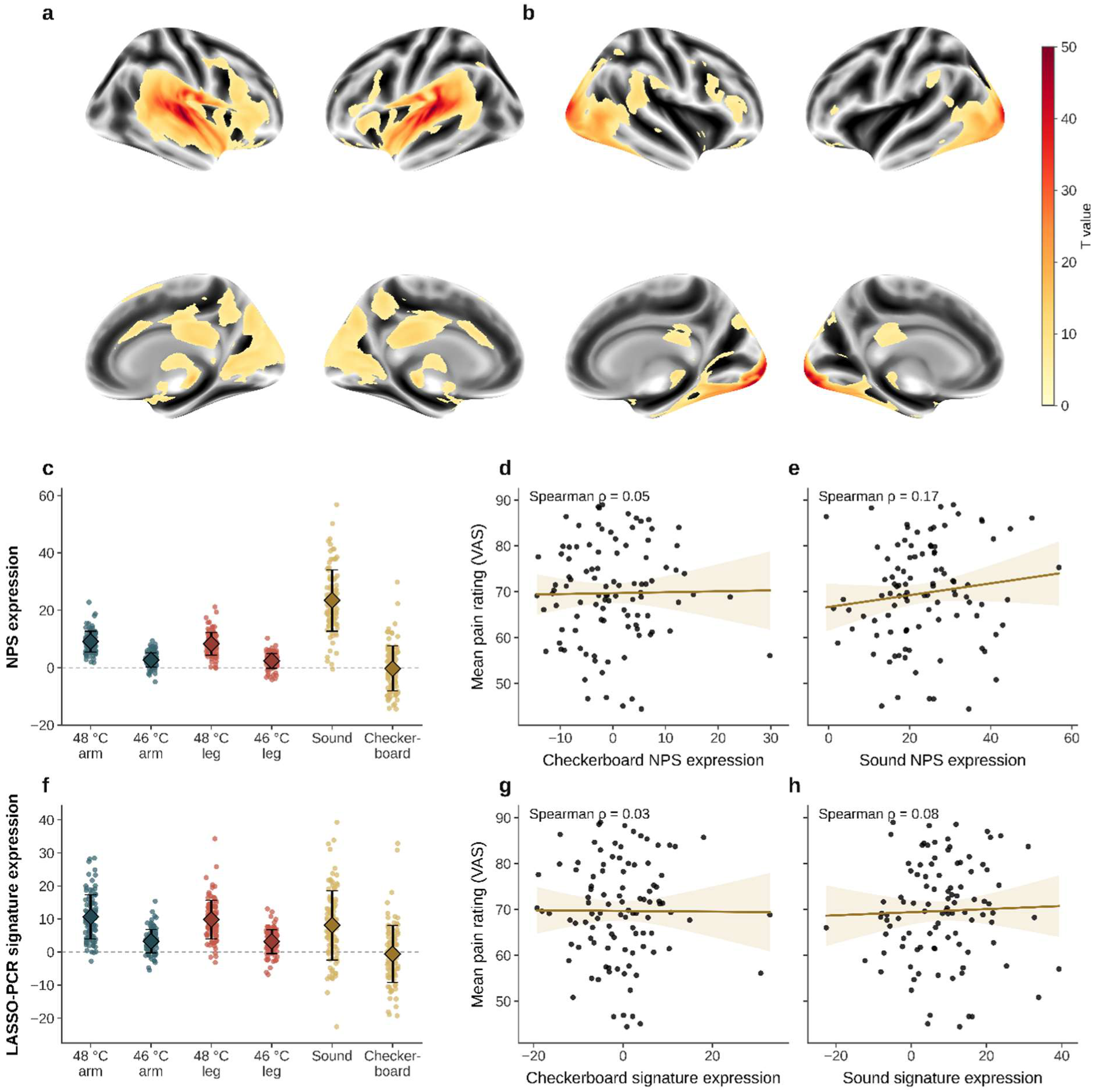
Expression of pain-related multivariate patterns during painful and non-painful sensory stimulation and their associations with pain sensitivity. **a,b,** Thresholded T maps for sound (**a**) and checkerboard (**b**) stimulation, displayed on the cortical surface. **c,f,** Expression of the Neurologic Pain Signature (NPS; **c**) and the 48 °C arm-derived LASSO-PCR pattern (**f**) during 48 °C arm, 46 °C arm, 48 °C leg, 46 °C leg, auditory (sound), and visual checkerboard stimulation in 101 participants. Coloured points represent individual participants, diamonds indicate group means, and error bars indicate ±1 s.d.; dashed horizontal lines denote zero expression. **d,e,** Associations between participants’ mean pain ratings across the four heat conditions and NPS expression during checkerboard (**d**; Spearman’s *ρ* =.05, *P*=.619) and sound (**e**; *ρ*=.17, *P*=.084) stimulation. **g,h,** Corresponding associations for the LASSO-PCR pattern during checkerboard (**g**; *ρ*=.03, *P*=.735) and sound (**h**; *ρ*=.08, *P*=.404) stimulation. In **d,e,g,h**, points represent individual participants, solid lines show ordinary least-squares fits, and shaded areas indicate 95% confidence intervals around the fitted lines. Although both multivariate patterns were expressed during non-painful stimulation, particularly during sound, their expression in these conditions was not significantly associated with pain sensitivity.

Despite this, pattern expression during the salient non-painful sensory conditions showed no statistically significant relationship with pain sensitivity. Mean pain ratings across the four heat conditions were not significantly associated with NPS expression during checkerboard stimulation (Spearman’s *ρ*=.05, *P*=.619; Fig. 5d) or sound stimulation (Spearman’s *ρ*=.17, *P*=.084; Fig. 5e). Likewise, pain ratings were not significantly associated with LASSO-PCR expression during checkerboard (Spearman’s *ρ*=.03, *P*=.735; Fig. 5g) or sound (Spearman’s *ρ*=.08, *P*=.404; Fig. 5h) stimulation. Corresponding linear models explained no more than 1.6% of the variance in pain. A complementary whole-brain mass-univariate analysis yielded the same result. Using the same analysis framework as for the painful-heat responses, we related sound- and checkerboard-evoked BOLD responses to mean pain ratings across the four heat conditions. No voxel showed a significant relationship between sensory-evoked response magnitude and mean pain ratings.

Thus, although pain-related multivariate patterns could be strongly expressed during salient non-painful sensory stimulation, the interindividual variation that tracked pain during noxious heat did not extend to auditory or visual responses. This dissociation argues against a simple general-responsivity account in which individuals reporting greater pain merely show larger neural responses to salient sensory stimulation across modalities.

### Behavioural and neural measures jointly predict pain

Pre-experiment behavioural sensitivity and pain-evoked neural responses provided partly complementary information about interindividual pain. Participants who required higher temperatures during pre-experiment calibration subsequently reported less pain during scanning (Spearman *ρ*=-.50; Fig. 6a). By contrast, NPS expression was strongly associated with mean pain across the four heat conditions (Spearman *ρ*=.63; Fig. 6b) and also covaried with pain reported in each individual heat condition. Importantly, calibration temperature and NPS expression were only weakly related (*r*=-.23, *P*=.026; variance inflation factor = 1.05; Fig. 6c), indicating that behavioural calibration and NPS response captured largely nonredundant individual differences.

**Fig. 6.**
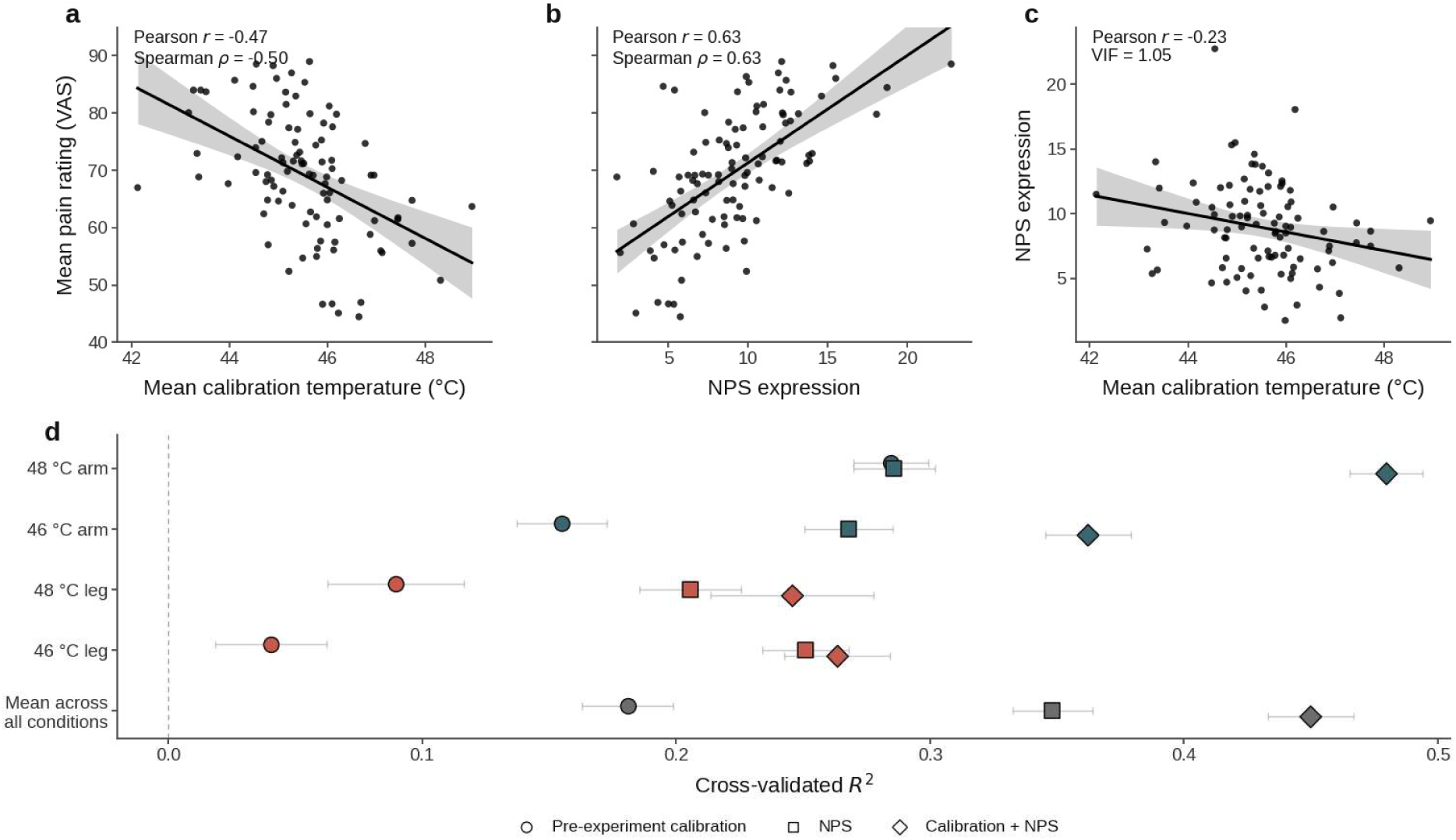
Behavioural and neural measures jointly predict interindividual pain. **a**, Association between mean pre-experiment calibration temperature and mean pain across the four experimental heat conditions in the paired calibration/NPS sample (Pearson *r*=-.47, Spearman *ρ*=-.50). **b**, Association between NPS expression measured during the 48 °C arm condition and mean pain across all four heat conditions in the full neural sample (Pearson *r*=.63, Spearman *ρ*=.63). **c**, Association between mean calibration temperature and 48 °C arm NPS expression in the paired sample (Pearson *r*=-.23; VIF = 1.05). In a–c, points represent participants, solid lines indicate ordinary least-squares fits and shaded regions denote 95% confidence intervals around the fitted lines. **d**, Cross-validated prediction of pain ratings from pre-experiment calibration (circles), 48 °C arm NPS expression (squares), and their combination (diamonds). The same 48 °C arm NPS measure was used as the neural predictor for every outcome. Points indicate mean R2 across 1,000 repeated fivefold cross-validation partitions and horizontal error bars indicate ±1 s.d. across partitions; identical folds were used for all three models in the paired sample. Blue, red and grey markers denote arm, leg and across-condition outcomes, respectively; the dashed vertical line denotes *R^2^*=0. Participant-bootstrap confidence intervals and paired prediction-swap permutation tests were used separately to quantify uncertainty in model-performance differences.

We therefore tested whether the two measures provided complementary predictive information in held-out participants. Using 1,000 repeated fivefold cross-validation runs, we compared models containing pre-experiment calibration, NPS expression, or both predictors. For mean pain across conditions, calibration alone explained 18.1% of held-out variance, whereas NPS expression explained 34.8%. Combining both predictors increased performance to 45.0% (Fig. 6d). Thus, the neural measure accounted for substantial variation in pain that was not captured by pre-experiment behavioural sensitivity, while calibration provided additional information beyond the neural response.

The combined model clearly outperformed calibration alone (Δ*R^2^*=.269, bootstrap 95% CI, .131 to .393; permutation *P*<.001), whereas its improvement over NPS alone was smaller and less certain (Δ*R^2^*=.103, 95% CI, -.010 to .212; *P*=.072). Thus, the neural measure contributed substantial predictive information beyond pre-experiment calibration, whereas the additional contribution of calibration beyond NPS was more limited. Across individual heat conditions, NPS outperformed calibration except for 48 °C arm stimulation, where the two performed similarly, and the combined model achieved the highest mean cross-validated *R^2^* (=.48) overall. The incremental benefit of adding calibration to NPS was supported for both arm conditions but not for the leg conditions.

Together, these analyses show that pain-evoked neural responses capture substantial interindividual variation in pain beyond pre-experiment behavioural sensitivity, while the two measures provide partly complementary predictive information across experimental conditions.

## Discussion

Pain-evoked BOLD responses scaled systematically with interindividual differences in subjective pain. Individuals reporting greater pain showed larger responses across distributed cortical, subcortical, brainstem and cerebellar systems responsive to noxious heat, and the same neural response measured during 48 °C arm stimulation covaried with pain reported at a lower temperature and at another body site. This between-person relationship was also expressed in distributed multivariate patterns: both the independently defined NPS and a data-driven LASSO-PCR pattern predicted pain in held-out participants and showed cross-condition generalization. By contrast, interindividual variation in auditory- and visual-evoked responses did not track pain sensitivity, arguing against a general tendency for individuals with greater pain to simply exhibit stronger sensory-evoked responses. Neural responses also captured information that was only partly shared with pre-experiment behavioural pain sensitivity. These convergent findings support the existence of a shared population-level scaling component in pain-evoked neural activity: under comparable experimental conditions, greater expression of pain-related neural responses is associated with greater subjective pain across individuals.

Our findings contrast with a growing literature suggesting that neural measures of pain fail to explain differences between individuals (Hoeppli et al., 2022; Tiemann et al., 2026; Lee et al., 2026; but see Zhang et al., 2025). Large-sample fMRI studies have reported little or no association between pain ratings and pain-evoked BOLD responses across individuals, despite clear sensitivity of the same responses to changes in stimulus intensity within individuals. The present findings show that a shared between-person scaling relationship between pain-evoked BOLD responses and subjective pain can be observed. Thus, previous null findings cannot be interpreted as evidence that such a population-level relationship is fundamentally absent. Rather, our data suggest that whether shared neural scaling becomes observable depends critically on how the underlying neural response is experimentally isolated and quantified.

Between-person pain differences were associated with response magnitude across distributed regions engaged by noxious heat, with substantial overlap with an independently defined heat-response map. These associations also generalized across stimulus intensity and body site. The same scaling principle extended to distributed multivariate representations, including the NPS, indicating that interindividual pain information was present both in regional response magnitude and in patterns integrating activity across the brain. This population-level scaling does not require the neural representation of pain to be identical across individuals. Previous work has shown that some components of pain representations are relatively consistent across people, whereas others, particularly in higher-order association cortex, show substantial interindividual variability (Kohoutová et al., 2022). Precision-imaging studies further demonstrate that person-specific neural patterns can capture pain fluctuations that do not transfer between individuals (Lee et al., 2026). Shared and individualized representations can therefore coexist: a common neural component may scale with pain across individuals while additional features remain for the individual.

A longstanding debate in pain neuroscience concerns the extent to which neural activity associated with nociceptive stimulation reflects pain-related processing or more general responses to salient sensory events (Davis, 1939; Downar et al., 2000; Mouraux et al., 2011; Legrain et al., 2011; Salomons et al., 2016). Distributed cortical responses elicited by painful stimulation can also be recruited by salient non-painful auditory, visual and somatosensory events, supporting an important contribution of modality-general salience and attentional processes. However, salience alone cannot explain the neural responses associated with pain: when painful heat and aversive sound are carefully matched for perceived intensity and autonomic arousal, pain-preferential responses remain, particularly in the posterior insular medial opercular region (Horing et al., 2019). Multivariate work similarly supports the coexistence of stimulus-general and pain-related representations (Čeko et al., 2022). Our findings extend this distinction from average response magnitude to interindividual variation. Although the NPS was expressed more strongly during non-painful auditory stimulation than during painful heat, individual differences in NPS expression during non-painful sensory stimulation did not track pain sensitivity. This suggests that salient stimuli may recruit the NPS in an on-switch-like manner, while between-person scaling with pain is a distinct property of the response. Thus, the scaling observed during painful heat cannot be attributed to a modality-general tendency for individuals with greater pain sensitivity to exhibit larger evoked BOLD responses across sensory conditions.

Which experimental features enabled the detection of robust between-person associations in the present study? A likely contributor is the definition of the pain-evoked BOLD response itself. Task-evoked fMRI responses are inherently contrastive, such that interindividual variation in both the target and reference conditions can contribute to the estimated response. “Rest” and “fixation” are not neutral baselines as they allow for (undetected) mental activity, and changing the reference condition can substantially alter the magnitude and spatial distribution of task-related activity (Stark & Squire, 2001; Büchel et al., 2016). This is particularly relevant for individual-difference analyses, because between-participant variability in the reference condition that is unrelated to the process of interest can attenuate associations between target-condition activity and behaviour. Our simulations illustrated this effect directly and motivated the use of sensory-matched non-painful warmth as the reference condition in the present study. However, the present data suggest that the choice of reference condition alone does not explain the observed associations. In a sensitivity analysis using responses estimated relative to the implicit baseline rather than 40 °C warmth, the spatial pattern and magnitude of the between-person associations were highly similar, with no statistically significant differences in voxelwise Spearman correlations across conditions (see Table S2). These findings suggest that the temporal structure of the experiment may have been more consequential than the specific choice of reference condition. Painful trials were embedded within a structured, event-rich sensory context, thereby limiting prolonged periods of unconstrained “rest” or “fixation” during which spontaneous differences in ongoing brain states may introduce additional between-person variability (Kucyi et al., 2013). Moreover, the implicit baseline in the present paradigm largely comprised periods temporally adjacent to stimulation rather than extended resting periods. Such periods may themselves contain pain-related information (for example interindividual variation in post-stimulus recovery or relief) and could therefore preserve rather than simply obscure meaningful between-person variation.

The rating scale may represent another important feature of the present design. Conventional pain scales anchored at ‘no pain’ provide no range for non-painful sensations, although such sensations can vary substantially in perceived intensity. Participants experiencing a stronger but still non-painful stimulus must therefore either continue to report zero or use values above zero to convey its intensity, creating ambiguity in where the transition into pain lies on the numerical scale. Experimental work on psychophysical pain scaling has identified precisely this problem and motivated scales that explicitly represent both non-painful and painful percepts (Madden et al., 2019). In our scale, pain threshold was positioned within the response range, allowing variation in non-painful sensation to be expressed below threshold and pain above it. This may have reduced between-person heterogeneity in response mapping and thereby preserved interindividual variation more related to pain itself. A related consideration is whether the stimulus used to estimate the neural response is consistently experienced as painful. Between-person associations were substantially stronger for 48 °C stimulation, which was painful for almost all participants, than for 46 °C stimulation, which fell below the pain threshold in a substantial proportion of participants and trials. This suggests that detecting BOLD responses that scale with pain across individuals may depend on using stimulation of sufficient intensity to reliably evoke pain across the sample.

Our findings have important implications for how neural measures should be positioned relative to subjective pain reports. Self-report remains the reference measure of a person’s consciously experienced pain (Davis et al., 2017; Vollert et al., 2026). Yet pain is a multidimensional experience shaped by interacting sensory, cognitive, affective, contextual and physiological processes, and different measurements need not map onto one another one-to-one (Tracey, 2011). Treating neural activity as an ‘objective’ version of subjective pain therefore imposes the wrong criterion: neural measures cannot establish whether another person’s pain is real, but they can provide complementary information about biological processes associated with that experience (Woo, 2026; Davis et al., 2017). The present results support this complementary view. Pre-experiment behavioural pain sensitivity and pain-evoked NPS expression were only weakly related, yet both carried substantial information about participants’ mean pain across repeated trials and experimental conditions. Importantly, combining the two measures explained up to 48% of the variance in pain in held-out participants. This degree of joint predictive performance despite limited covariance between the predictors argues against viewing neural and behavioural measures as interchangeable readouts of a single underlying quantity. Instead, the results support a multidimensional account in which distinct sources of interindividual variation jointly shape subjective pain (Mogil, 2021; van der Miesen et al., 2019; Woo et al., 2017; Keuter et al., 2026).

As the present study focused on acute experimental heat pain in healthy participants, it remains unknown whether the same between-person scaling extends to other pain modalities, such as mechanical pain, or generalizes to spontaneous or chronic pain. The extent of generalization also remains to be established across independent samples, as cross-condition effects were tested within the same cohort. The observed associations are correlational and therefore do not establish that variation in pain-evoked BOLD responses causes differences in subjective pain. Moreover, BOLD is an indirect measure of neural activity, and interindividual differences in BOLD responses may also reflect variation in neurovascular coupling and hemodynamic physiology (Logothetis et al., 2001; Handwerker et al., 2004; Epp et al., 2026; Goltermann et al., 2026). However, our findings provide evidence that pain-evoked BOLD responses contain a shared population-level component that scales with subjective pain across individuals. This challenges the view that pain-related fMRI responses can only track pain within individuals but lack meaningful quantitative structure between individuals. Shared neural scaling and person-specific representations are therefore not mutually exclusive but may constitute complementary levels of organization through which pain varies across people.

## Methods

### Sample

A total of 110 healthy volunteers were recruited through online advertisements posted on Stellenwerk (www.stellenwerk.de) and through word of mouth. To approximate the sample characteristics of Hoeppli et al., recruitment was designed to include a comparatively heterogeneous group of participants. Before enrollment, participants were screened for study-specific and MRI-related exclusion criteria. Individuals were excluded if they were younger than 18 or older than 44 years; had insufficient visual acuity that could not be corrected using contact lenses; had contraindications to MRI, such as claustrophobia or a cardiac pacemaker; were currently participating in a pharmacological study or regularly taking medication, including analgesics; had used analgesics within 24 hours before the experiment; were pregnant or breastfeeding; had a chronic pain condition; met the screening criterion for manifest depression, defined as a Beck Depression Inventory-II score of 14 or higher; met the screening criterion for somatic symptom disorder, defined as a Patient Health Questionnaire score of 10 or higher; reported other neurological, psychiatric, dermatological, or inner-ear conditions; or had a head circumference greater than 60 cm, owing to constraints imposed by the MRI head coil and headphones. Eligible participants were scheduled for a single laboratory visit. Of the 110 participants invited to the laboratory, nine were excluded from its final sample because of thermode malfunctions (n = 7), excessive head motion during MRI acquisition (n = 1), or discontinuation of the session due to claustrophobia (n = 1). The final sample comprised 101 participants (mean age, 27.4 ± 6.2 years; range, 18-44). Sex was recorded as female for 54 participants and male for 45; and other/unspecified for two. Data collection took place between March 2025 and January 2026. The study was conducted in accordance with the principles of the World Medical Association’s Declaration of Helsinki and was approved by the local ethics committee of the Hamburg Medical Association (Ethikkommission der Ärztekammer Hamburg, Code 2024-101416-BO-ff).

### Experimental protocol

Participants attended a single laboratory session lasting approximately 3.5-4 hours. At the beginning of the visit, a study physician provided information about the MRI examination and assessed participants’ eligibility for scanning. Participants then provided written informed consent and received a detailed explanation of the experimental procedures and the overall structure of the session. Before entering the MRI scanner, participants underwent thermal calibration on the left forearm to determine their heat-pain threshold and tolerance. This was followed by a thermal withdrawal task using thermal stimulation at 46°C and 48°C on the left forearm (Keuter et al., 2026). Participants then completed the pain task during functional MRI acquisition, followed by structural imaging, including T1-weighted and diffusion-weighted scans. After leaving the scanner, participants completed a set of questionnaires and were debriefed.

### Thermal pain calibration

The thermal calibration procedure was adapted from Horing and Büchel (2022). Heat stimuli were applied to the left forearm from a 32 °C baseline with heating and cooling rates of 10 °C s-1. An adaptive procedure was first used to estimate the individual heat-pain threshold, after which participants rated a range of suprathreshold temperatures on a continuous scale from 0 (“no sensation”) to 100 (“unbearably painful”), with 50 indicating “minimally painful”. A linear model relating stimulus temperature to perceived intensity was fitted for each participant and used to estimate the temperatures corresponding to ratings of 50, 60, 70 and 80. These individualized temperatures were not used during fMRI, which employed fixed stimulus temperatures. Instead, their mean served as a pre-experiment behavioural measure of pain sensitivity.

### Thermal pain task

During functional MRI, participants received fixed-temperature heat stimulation at 46 °C and 48 °C on the volar aspect of the left forearm and left calf (Fig. 1a). Thermal stimulation was delivered using MRI-compatible contact heat-evoked potential stimulator thermodes equipped with 30 × 30 mm² Peltier elements (CHEPS; Medoc, Israel). The same stimulus temperatures were used for all participants. Stimulation site varied across runs, and across the experiment each participant received 12 trials at each combination of temperature and body site. Temperature order and intertrial sensory events were pseudorandomized using participant- and run-specific trial sequences.

The thermode was maintained at a baseline temperature of 32 °C between thermal events and heated and cooled at approximately 10 °C s-1. Target temperatures were maintained for 8 s. Each painful trial began with a white fixation cross presented for 2 s. At thermal-stimulus onset, the fixation cross turned red. After thermal stimulation, a white fixation cross was presented for a jittered interval of 2–5 s before the rating period.

Participants rated perceived stimulus intensity on a continuous visual analogue scale ranging from 0 (“no sensation”) to 100 (“unbearably painful”), with 50 labelled “minimally painful” and thus defining the transition from non-painful to painful sensation. Ratings were provided using an MRI-compatible button box by moving a cursor to the left or right. To reduce anchoring to a common starting value, the initial cursor position was randomized between values of 26 and 76 on each trial. The scale was displayed for 6 s, during which participants could continuously adjust their response; the final cursor position was recorded as the trial rating.

Painful trials were separated by intertrial periods of 10–16 s containing one of three sensory event types: non-painful thermal stimulation, auditory stimulation or visual stimulation. Non-painful thermal events consisted of 20 °C or 40 °C stimulation delivered to the corresponding body site and lasted 10 s. The 40 °C warmth condition served as the sensory-matched thermal reference for the principal pain-evoked BOLD contrasts. Auditory events consisted of a 2-s, 1,000-Hz tone presented through MRI-compatible headphones at a fixed level of 90 dB SPL, and visual events consisted of a centrally presented reversing checkerboard displayed for 2 s. Both auditory and visual events were selected to provide salient, non-nociceptive sensory stimulation, consistent with prior studies using unpleasantness-calibrated tones and flickering checkerboards as aversive or high-salience stimuli (Forkmann et al., 2013; Horing & Büchel, 2022; Indovina & Macaluso, 2007). Each run contained 12 non-painful thermal events (six 20 °C, six 40 °C), six auditory events and six visual events. The order of sensory events was pseudorandomized within each run. The broader experimental protocol also included cold stimulation at 0 °C and 3 °C; these conditions were not analysed in the present manuscript.

### MRI acquisition

MRI data were acquired on a 3-T Siemens PRISMA (Siemens Healthineers, Erlangen, Germany) using a 64-channel head coil. Functional and T1-weighted anatomical images were acquired during the same scanning session.

### Functional MRI

BOLD functional images were acquired using a multiband T2*-weighted gradient-echo echo-planar imaging sequence. Each functional run comprised 474 volumes acquired with the following parameters: repetition time (TR), 1,975 ms; echo time (TE), 26 ms; flip angle, 70°; 66 contiguous near-axial slices acquired in descending order; slice-stack tilt, approximately 16°; voxel size, 2 × 2 × 2 mm³; field of view, 224 × 224 mm²; acquisition matrix, 112 × 112; and anterior-to-posterior phase encoding. Parallel imaging was applied with an in-plane acceleration factor of 2 and a simultaneous multislice factor of 2, using 48 phase-encoding reference lines. Echo spacing was 0.6 ms, the EPI factor was 112 and receiver bandwidth was 2,030 Hz per pixel. Fat saturation was applied and no partial-Fourier acquisition was used. Acquisition time was approximately 16 min per run.

A dual-echo gradient-echo field map was acquired for susceptibility-distortion correction. The field map comprised magnitude and phase images acquired with TR = 726 ms, TE1 = 5.51 ms, TE2 = 7.97 ms, flip angle = 40°, 66 contiguous slices, voxel size = 3 × 3 × 2 mm³, field of view = 224 × 224 mm², acquisition matrix = 74 × 74, anterior-to-posterior phase encoding and receiver bandwidth = 340 Hz per pixel. Field-map acquisition lasted approximately 1 min 50 s.

### T1-weighted anatomical imaging

A high-resolution T1-weighted anatomical image was acquired using a custom inversion-prepared three-dimensional FLASH sequence with MPRAGE-like contrast. Acquisition parameters were TR = 7.1 ms, TE = 2.98 ms, inversion time = 1,100 ms, flip angle = 9° and receiver bandwidth = 240 Hz per pixel. The acquisition comprised 240 coronal partitions with a voxel size of 1 × 1 × 1 mm³, a field of view of 256 × 192 × 240 mm³, an acquisition matrix of 256 × 192 × 240 and right-to-left phase encoding. One average was acquired, resulting in an acquisition time of approximately 7 min 22 s.

### Statistical analyses

#### Preprocessing of MRI data

Imaging data and associated metadata were organized according to the Brain Imaging Data Structure (BIDS, Gorgolewski et al., 2016). Preprocessing was performed in MATLAB 2022b using SPM12 and the SPM BIDS Pipeline (https://github.com/ChristianBuechel/spm_bids_pipeline). The first five volumes of each functional run were discarded before preprocessing to allow the MR signal to reach a steady state. Functional images were first corrected for differences in slice-acquisition timing. Slice-specific acquisition times were specified for the 66-slice multiband acquisition, and all slices were temporally referenced to the midpoint of the repetition time (987.5 ms; TR = 1.975 s). Head-motion correction was subsequently performed jointly across functional runs using a two-stage rigid-body realignment procedure. During the first stage, motion parameters were estimated using a quality setting of 0.95, a sampling separation of 1.5 mm, a 1-mm estimation smoothing kernel and second-degree B-spline interpolation. Only a mean functional image was generated at this stage.

The T1-weighted image was segmented into grey matter, white matter, cerebrospinal fluid, bone, soft tissue and background using SPM’s unified segmentation procedure and an enhanced six-class tissue-probability map provided with the pipeline. Segmentation used a bias-regularization parameter of 0.001 and a bias-field smoothing kernel of 60 mm. Native-space grey- and white-matter segments were additionally generated for DARTEL registration. A skull-stripped anatomical image was created by retaining T1-weighted voxels for which the combined grey- and white-matter probability exceeded 0.2.

To align functional and anatomical images, the six tissue segments were smoothed with a 3-mm full-width at half-maximum (FWHM) Gaussian kernel and combined into a participant-specific tissue-probability map. The mean functional image was then nonlinearly registered to this participant-specific anatomical representation using SPM’s nonlinear normalization procedure and resampled at 1.5-mm isotropic resolution using fourth-degree B-spline interpolation. Spatial normalization was estimated using DARTEL (Ashburner, 2007). Native-space grey- and white-matter segments were registered to a predefined six-stage DARTEL template using three optimization iterations at each stage. The resulting DARTEL flow field was combined with the nonlinear EPI-to-T1 deformation to generate transformations from native functional space to anatomical space and DARTEL template space. These transformations were retained for subsequent normalization of participant-level statistical images.

A participant-specific brain mask was generated from the sum of the grey- and white-matter tissue segments. The mask was transformed into native functional space, smoothed with a 3-mm Gaussian kernel and binarized. Motion correction was then repeated using a two-pass realignment procedure weighted by this mask, reducing the influence of non-brain tissue, including the eyes. All slice-time-corrected functional volumes were resliced during this final stage using fourth-degree B-spline interpolation. Voxels that moved outside the acquired field of view were masked during reslicing. The six rigid-body realignment parameters were retained for subsequent nuisance modelling.

The preprocessed functional time series remained in native functional space and were not spatially smoothed before first-level model estimation. Skull-stripped anatomical images, tissue segments and mean functional images were transformed to DARTEL template space for quality assessment. Group mean and variance images were generated to evaluate the consistency of spatial registration across participants. Participant-level statistical images were subsequently transformed to template space and smoothed with a 6-mm FWHM Gaussian kernel.

For tissue-based nuisance modelling, principal-component time series were extracted separately for each functional run. Six principal components were obtained from once-eroded white-matter and cerebrospinal-fluid masks thresholded at a tissue probability of 0.90, yielding 12 tissue-based regressors. Six additional principal components were extracted from each of two 4-mm-radius spherical regions positioned near the posterior ends of the lateral ventricles at template-space coordinates *x, y, z* = 27, -43, 16.5 and -25.5, -46, 16 mm, yielding a further 12 regressors.

Cardiac and respiratory recordings were converted to BIDS-compatible physiological files and processed using the TAPAS PhysIO toolbox (Kasper et al., 2017). Physiological nuisance regressors were generated using RETROICOR with third-order cardiac, fourth-order respiratory and first-order cardiorespiratory interaction terms, yielding 18 regressors per run.

#### First-level general linear models

First-level general linear models (GLMs) were estimated separately for each participant in SPM using unsmoothed preprocessed functional images in native space. Functional runs were concatenated into a single model using `spm_fmri_concatenate`, with run boundaries and run-specific effects explicitly modelled. Functional data were restricted to periods containing modelled experimental events, retaining an additional 8 s after the final event of each run. Task events were modelled as boxcar regressors with their experimentally defined durations and convolved with the canonical hemodynamic response function without temporal or dispersion derivatives.

Painful heat stimulation was modelled separately for 46 °C and 48 °C stimulation at the arm and leg. Non-painful thermal stimulation at 20 °C and 40 °C was likewise modelled separately for body site. Auditory and visual checkerboard events were modelled using separate regressors. Thermal ramp-up periods, ramp-down periods and pain-rating periods were included as additional regressors but were not included in contrasts of interest.

Nuisance regressors comprised the six rigid-body realignment parameters, their first temporal derivatives, the squared realignment parameters and squared derivatives, yielding 24 motion regressors. Additional nuisance regressors comprised the physiological regressors derived from concurrent cardiac and respiratory recordings, component time series extracted from white matter and cerebrospinal fluid and time series from the two ventricular regions of interest. Continuous nuisance regressors were normalized before inclusion in the design matrix. Low-frequency signal drifts were removed using a high-pass filter with a cutoff period of 120 s. Models were estimated using ordinary least squares without global signal normalization or an explicitly specified serial-autocorrelation model. Estimation was restricted to the participant-specific whole-brain mask derived during preprocessing.

The primary heat contrasts compared each painful stimulus with 40 °C warmth at the same body site: 48 °C arm > 40 °C arm, 46 °C arm > 40 °C arm, 48 °C leg > 40 °C leg and 46 °C leg > 40 °C leg. Condition-specific auditory and checkerboard contrast images were additionally retained for the sensory-responsivity analyses. Contrast images were transformed from native functional space to the study template using the deformation fields obtained during preprocessing and smoothed with a 6-mm FWHM Gaussian kernel before group-level analysis.

### Behavioural measures

For each participant, mean pain ratings were calculated separately for the 46 °C arm, 48 °C arm, 46 °C leg and 48 °C leg conditions by averaging the 12 trial ratings available for each temperature-by-site combination. Within-participant rating variability was quantified as the standard deviation across the same 12 trials. Mean pain across the experiment was calculated as the arithmetic mean of the four condition-specific means. For visualization of the calibration data in Fig. 1, outlying temperature estimates were identified separately at each target rating using Tukey’s 1.5 × interquartile-range rule. For analyses comparing behavioural calibration with neural measures, behavioural pain sensitivity was quantified as the mean of the estimated temperatures corresponding to target ratings of 50, 60, 70 and 80. Participants were required to have valid estimates at all four target ratings. The resulting paired calibration-imaging sample comprised 96 participants.

### Whole-brain interindividual associations between pain ratings and fMRI responses

Whole-brain between-participant associations were assessed using Spearman rank correlations between participant-level contrast estimates and pain ratings. Analyses were restricted to a common group-coverage mask and included 101 participants with complete heat-fMRI data and ratings. The four heat contrasts (48 °C arm - 40 °C arm, 46 °C arm - 40 °C arm, 48 °C leg - 40 °C leg and 46 °C leg - 40 °C leg) were each tested against the four corresponding heat-rating measures.

For each analysis, contrast estimates were rank-transformed independently at each voxel and correlated with ranked participant ratings. Spearman coefficients were converted to approximately normally distributed statistics as

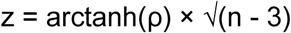

Statistical significance was determined using a two-sided whole-brain maximum-statistic permutation procedure. Participant ratings were randomly permuted 10,000 times; for each permutation, the largest absolute *z* value across all voxels was retained to form the null distribution of the maximum statistic. Voxelwise family-wise error (FWE)-corrected *P* values were obtained relative to this distribution, and *P*_FWE_ < 0.05 was considered significant.

### Overlap with heat-responsive regions

To determine whether voxels showing significant associations between BOLD responses and pain ratings were located within regions generally responsive to noxious heat, the positive FWE-significant map from the primary 48 °C arm analysis was compared with two heat-response maps. The first was the positive voxelwise-FWE-corrected second-level 48 °C response map obtained from the present sample; this comparison was descriptive because the two maps were derived from the same participants. The second was an independent high-heat response map derived from Hoeppli et al. (2022). The independent map comprised high-heat responses thresholded at |*z*| ≥ 3.1 with cluster-level FWE correction at *P* < 0.05 and was transformed to the present study template. For each reference map, overlap was quantified as the number and proportion of voxels showing associations between BOLD responses and pain ratings contained within the heat-responsive mask.

### Cross-condition generalization of associations between fMRI responses and pain ratings

To test whether the neural response measured in one condition captured pain differences expressed under other conditions, the 48 °C arm - 40 °C warmth contrast was held fixed and entered into four separate whole-brain analyses using pain ratings from 48 °C arm, 46 °C arm, 48 °C leg and 46 °C leg stimulation. Each analysis used the same Spearman correlation and permutation-based voxelwise FWE procedure described above. A union map was constructed across the four thresholded association maps, and each voxel was classified according to the number of rating measures for which it showed a significant association, irrespective of association direction. These analyses assess cross-condition generalization within the same participant sample and were not treated as independent out-of-sample prediction tests. In a complementary multivariate analysis, NPS expression measured from the same 48 °C arm contrast was related to each participant’s mean pain across the four heat conditions using Spearman correlation and ordinary least-squares regression.

### Neurologic Pain Signature

Expression of the independently developed Neurologic Pain Signature (NPS; Wager et al., 2013) was calculated by applying the published fixed NPS weight pattern to each participant’s first-level contrast image. Pattern expression was quantified as the dot product between voxelwise contrast values and the corresponding NPS weights. NPS weights were fixed throughout and were never estimated from the present sample. Scores were obtained separately for the four heat contrasts and for the auditory and checkerboard contrasts.

For prediction of 48 °C arm pain, NPS expression from the 48 °C arm - 40 °C warmth contrast was evaluated using the same repeated outer-fold assignments used for the LASSO-PCR analysis described below. Because the NPS itself requires no fitting, only a univariate linear calibration between NPS expression and pain rating was estimated within each training fold; the resulting intercept and slope were then applied to the held-out participants. The outer cross-validation comprised five repeats of fivefold cross-validation. Each participant therefore received one out-of-fold prediction per repeat, and predictions were averaged across repeats before calculating final performance. Performance was quantified using Pearson correlation, Spearman correlation, cross-validated *R^2^*, mean absolute error (MAE) and root-mean-square error (RMSE). Thus, the reported NPS prediction metrics reflect held-out participants while leaving the NPS spatial weights completely independent of the present dataset.

### LASSO-PCR multivariate model

A data-driven multivariate model was trained to predict 48 °C arm pain ratings from the corresponding 48 °C arm - 40 °C warmth contrast. The feature space was restricted using the independent high-heat-responsive mask from Hoeppli et al. (2022), comprising the union of positive and negative responses at |*z*| ≥ 3.1, intersected with the present study’s common group-coverage mask. This restricted the model to voxels independently responsive to high-intensity heat while avoiding voxel selection based on pain ratings in the present sample.

Model performance was assessed using repeated nested cross-validation. The outer loop consisted of fivefold cross-validation repeated five times. All preprocessing and hyperparameter selection were performed independently within each training fold. Voxel values were first standardized using the mean and standard deviation of the outer training data. Principal-components analysis (PCA) was then fitted to the standardized training data using randomized singular-value decomposition, and the resulting component scores were again standardized. A least-absolute-shrinkage-and-selection-operator (LASSO) regression was fitted to the principal-component scores.

The number of retained principal components and LASSO regularization parameter were selected jointly within a fivefold inner cross-validation loop by minimizing validation mean-squared error. Standardization, PCA and model fitting were always estimated exclusively from the relevant training data and then applied without refitting to validation or test participants.

For each outer fold, the model selected by inner cross-validation was applied to the held-out participants. Raw linear predictions were retained without truncation to the rating range. Each participant received one out-of-fold prediction in each of the five outer repeats, and predictions were averaged across repeats before final performance was calculated. Predictive performance was summarized using Pearson *r*, Spearman’s *ρ*, cross-validated *R^2^*, MAE and RMSE.

After cross-validated performance had been established, a final LASSO-PCR model was fitted to the full sample using the 48 °C arm contrast and 48 °C arm pain ratings. Hyperparameters were selected by fivefold internal cross-validation using the same candidate grids. The fitted principal-component coefficients were back-projected through PCA and both standardization steps to obtain voxelwise coefficients in the original contrast-image space. Pattern expression was then calculated as the dot product between these raw voxel weights and each participant’s contrast image; the model intercept was not included in the pattern-expression score. This full-sample pattern was applied to the 48 °C arm, 46 °C arm, 48 °C leg and 46 °C leg contrasts, as well as to auditory and checkerboard contrasts.

Associations between full-sample 48 °C arm-derived LASSO-PCR expression and pain ratings from the four heat conditions were used to assess within-cohort cross-condition generalization and were not interpreted as independent out-of-sample prediction. Finally, correspondence between NPS and LASSO-PCR expression was quantified using Pearson correlations separately within each heat condition, using the corresponding neural contrast for both patterns.

### Sensory-responsivity analyses

To test whether between-person pain associations could be explained by a general tendency to exhibit large sensory-evoked BOLD responses, NPS and LASSO-PCR pattern expression were quantified during non-painful auditory and visual checkerboard stimulation. NPS expression was calculated using the same fixed NPS weights described above. LASSO-PCR expression was calculated by applying the full-sample 48 °C arm-derived raw voxel-weight map to the auditory and checkerboard contrast images using the same dot-product definition used for the heat conditions.

For each pattern and sensory condition, expression values were summarized across participants using the mean and standard deviation. Associations with pain sensitivity were tested against each participant’s mean pain rating across the four heat conditions using Spearman rank correlation. Ordinary least-squares regressions were additionally fitted to quantify the proportion of linear variance in mean pain explained by sensory-condition pattern expression.

A complementary mass-univariate analysis related auditory- and checkerboard-evoked contrast estimates to mean pain across the four heat conditions at each voxel. These analyses used the same whole-brain Spearman statistic, 10,000-permutation maximum-|*z*| procedure and voxelwise FWE threshold of *P*_FWE_ < 0.05 used for the heat analyses.

### Combined behavioural and neural prediction

We next tested whether pre-experiment behavioural pain sensitivity and pain-evoked NPS expression provided complementary information about pain during scanning. The behavioural predictor was each participant’s mean calibration temperature across target ratings of 50, 60, 70 and 80. The neural predictor was NPS expression from the 48 °C arm - 40 °C warmth contrast. Importantly, this same 48 °C arm NPS measure was used as the neural predictor for every pain outcome. Analyses comparing behavioural and neural predictors were restricted to 96 participants with complete, non-outlying calibration data and valid NPS expression. The full 101-participant imaging sample was retained for descriptive analyses involving NPS alone.

Before predictive modelling, associations between mean calibration temperature, NPS expression and pain were characterized using Pearson and Spearman correlations. Collinearity between calibration and NPS was quantified using the variance inflation factor.

Three ordinary least-squares models were then compared: calibration alone, NPS expression alone and calibration plus NPS expression. Outcomes were pain ratings for 48 °C arm, 46 °C arm, 48 °C leg and 46 °C leg stimulation and the mean across all four conditions. Predictive performance was evaluated using 1,000 repeated fivefold cross-validation partitions. For every repetition, participants were randomly assigned to five folds, and identical folds were used for all three models and all model comparisons. Regression coefficients, including the intercept, were estimated exclusively in the training participants and applied to the corresponding held-out fold. Each participant therefore received one out-of-fold prediction per repetition.

For each repetition and model, cross-validated *R^2^* was calculated from the complete set of out-of-fold predictions. The primary performance estimate was the mean *R^2^* across the 1,000 repeated partitions; the standard deviation across partitions quantified sensitivity to fold assignment and is shown in Fig. 6d.

For participant-level uncertainty and paired model comparisons, out-of-fold predictions were first averaged across the 1,000 repetitions for each participant. Ninety-five percent confidence intervals for *R^2^* and pairwise differences in *R^2^* were then obtained from 20,000 participant bootstrap samples drawn with replacement. Pairwise model comparisons were additionally evaluated using 20,000 prediction-swap permutations: for each permutation, the averaged out-of-fold predictions from the two models being compared were randomly exchanged within participants with probability 0.5, and the resulting difference in *R^2^* was compared with the observed difference. Two-sided permutation *P* values are reported in the main text. The bootstrap and permutation procedures operated on the fixed participant-level averaged out-of-fold predictions and did not refit the models within each resample. This inference therefore quantifies uncertainty in the paired out-of-fold predictions, whereas the repeated cross-validation distribution quantifies variation attributable to fold assignment.

### Statistical reporting

Unless otherwise stated, statistical tests were two-sided. Correlation coefficients are reported as Pearson *r* or Spearman’s ρ as appropriate. Linear-model goodness of fit is reported as *R^2^*, whereas *R^2^* from held-out observations is denoted cross-validated *R^2^*. Whole-brain analyses were corrected for multiple comparisons using permutation-based voxelwise FWE control as described above. Cross-condition associations performed within the same participant sample were treated as generalization analyses and not as independent out-of-sample prediction.

Behavioural and multivariate analyses were performed in Python using NumPy, SciPy, pandas, nibabel, nilearn and scikit-learn. MRI preprocessing and first-level modelling were performed in MATLAB R2022b and SPM12.

### Data and code availability

The processed data required to reproduce the analyses and figures are publicly available at https://github.com/olegolt/painBOLDscale/tree/main/data. The code used for data processing, statistical analyses, and figure generation is available in the same GitHub repository at https://github.com/olegolt/painBOLDscale.

## Acknowledgements

We thank Helene Rittmeister for her assistance with data collection, Katrin Bergholz, Waldemar Schwarz and Kathrin Wendt for radiographic assistance during MR data collection, and Jürgen Finsterbusch for providing the MR sequence. The authors used a large language model (GPT-6, OpenAI) to assist with code formatting and English language editing during manuscript preparation.

## Author contributions

Conceptualization: OG, LK, DR, UB, CB; Methodology: OG, LK, LA, CB; Formal analysis: OG, LK, JJ, CB; Investigation: OG, LK, JJ; Visualization: OG, LK; Funding acquisition: OG, CB; Project administration: OG, LK, CB; Supervision: CB; Writing – original draft: OG; Writing – review & editing: OG, LK, JJ, LA, DR, UB, CB

