## Supplementary for "Pain-evoked neural activity scales with subjective pain across individuals"

* contributed equally

### Supplementary Methods

#### Simulation study

To illustrate how between-participant variability in a reference condition can attenuate an association between task-evoked activity and behaviour, we performed a conceptual simulation in which the neural quantity of interest was defined as the difference between a pain-condition response and an independent reference-condition response. Each simulated dataset comprised 100 participants. Pain ratings were sampled from a normal distribution (mean = 50, s.d. = 15; truncated to 0–100). Participant-specific pain-condition responses had a mean of 1% signal change and a between-participant s.d. of 1% signal change and were generated to have an underlying Pearson correlation of $r=.50$ with pain ratings. Reference-condition responses were sampled independently of both pain responses and ratings from a zero-mean Gaussian distribution. Reference-condition variability was expressed relative to the between-participant s.d. of the pain-condition response. For each participant, the observed contrast was calculated as the pain-condition response minus the reference-condition response. We then systematically increased reference-condition variability from zero to three times the between-participant variability of the pain response while keeping the underlying pain–rating association unchanged. For each variability level, we calculated the Pearson correlation between pain-minus-reference contrast values and pain ratings. The simulation was repeated 10,000 times per variability level, and the mean correlation and its 2.5th and 97.5th percentiles across repetitions were retained. To illustrate the consequences in a voxelwise setting, we additionally simulated whole-brain datasets containing 100,000 voxels, of which 5,000 contained a true association between pain-condition responses and ratings and 95,000 were null. For true-effect voxels, pain-condition responses were generated with an underlying correlation of $r=0.50$ with ratings; responses at null voxels were generated independently of ratings. Independent reference-condition variability was then added at relative s.d. ratios of 0.5, 1, 1.5, 2 and 3, and pain-minus-reference contrasts were calculated for each participant and voxel. Voxelwise Pearson correlations with pain ratings were tested using two-sided tests and corrected for multiple comparisons using the Benjamini–Hochberg false-discovery-rate procedure at $q=0.05$. The whole-brain simulation was repeated 100 times. Distributions of recovered correlations and detection rates were summarized across repetitions.

#### Comparison of sensory-matched and implicit-baseline contrasts

To assess whether the choice of reference condition affected the association between pain ratings and BOLD responses, we analysed both the heat-minus-warmth contrast and the corresponding heat-versus-implicit-baseline contrast for each of the four heat conditions. The analyses used the same paired sample of 101 participants, each with all eight contrasts and all four pain ratings, and the same group-coverage mask as the primary analysis. At each voxel, contrast estimates and the matching pain rating were rank-transformed across participants, and Spearman correlations were calculated separately for the two reference conditions.

For each heat condition, we quantified the voxelwise difference as the correlation for the heat-minus-warmth contrast minus the correlation for the heat-versus-implicit-baseline contrast. We tested this difference using 10,000 within-participant label-swap permutations: for each participant, the two contrast-specific rank values were randomly exchanged, and the voxelwise correlation differences were recalculated. For each permutation, we retained the largest absolute difference across the brain mask. Comparing each observed voxelwise difference with this max-statistic null distribution provided two-sided whole-brain family-wise error correction at $\alpha = .05$. The voxelwise correlation distributions and peak correlations are descriptive; the count of FWE-significant voxels summarizes the inferential comparison (Table S2).

### Supplementary Figures

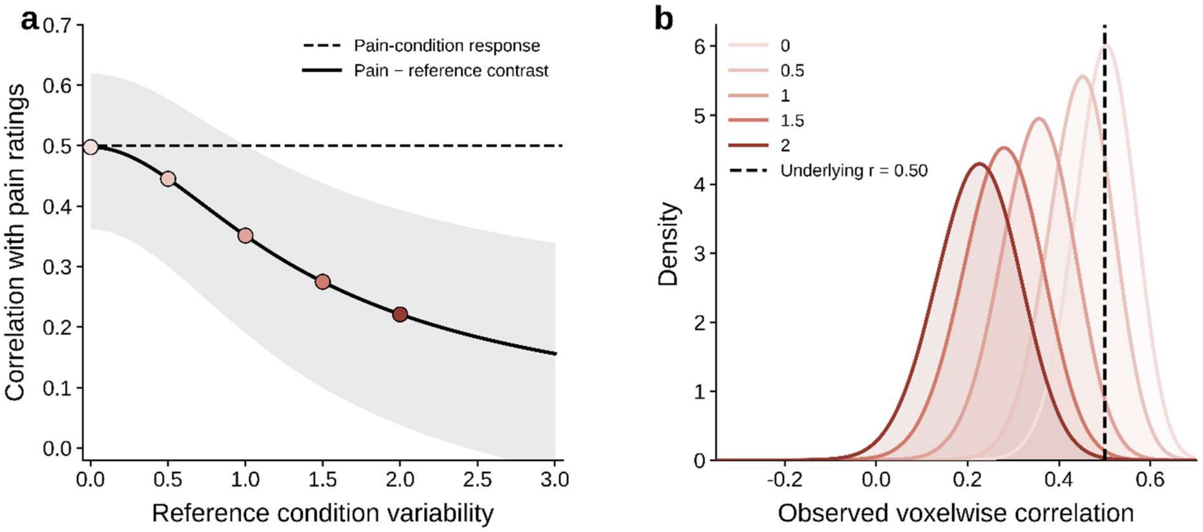


**Fig. S1 | Reference-condition variability attenuates between-participant associations between neural responses and pain ratings. a,** Simulated association between pain ratings and pain contrast estimates as a function of increasing between-participant variability in the reference condition. The underlying pain-condition response was generated with a population correlation of $r = 0.50$ with pain ratings (dashed line), while independent, behaviourally unrelated reference-condition responses were subtracted with increasing variability relative to the pain-condition response. The solid line shows the mean Pearson correlation across 10,000 simulated datasets ($n = 100$ participants each), and the shaded area indicates the 2.5th–97.5th percentile interval across simulations. Coloured circles mark reference-variability ratios of 0, 0.5, 1, 1.5 and 2. **b,** Distributions of observed voxelwise correlations for the corresponding reference-variability ratios in simulated whole-brain datasets comprising 5,000 voxels with an underlying pain–rating association ($r = 0.50$) and 95,000 null voxels. Curves represent the average estimated correlation densities across 100 independent simulations. The dashed vertical line indicates the underlying correlation. Increasing reference-condition variability attenuates observed associations despite an unchanged underlying relationship between pain-condition responses and pain ratings.

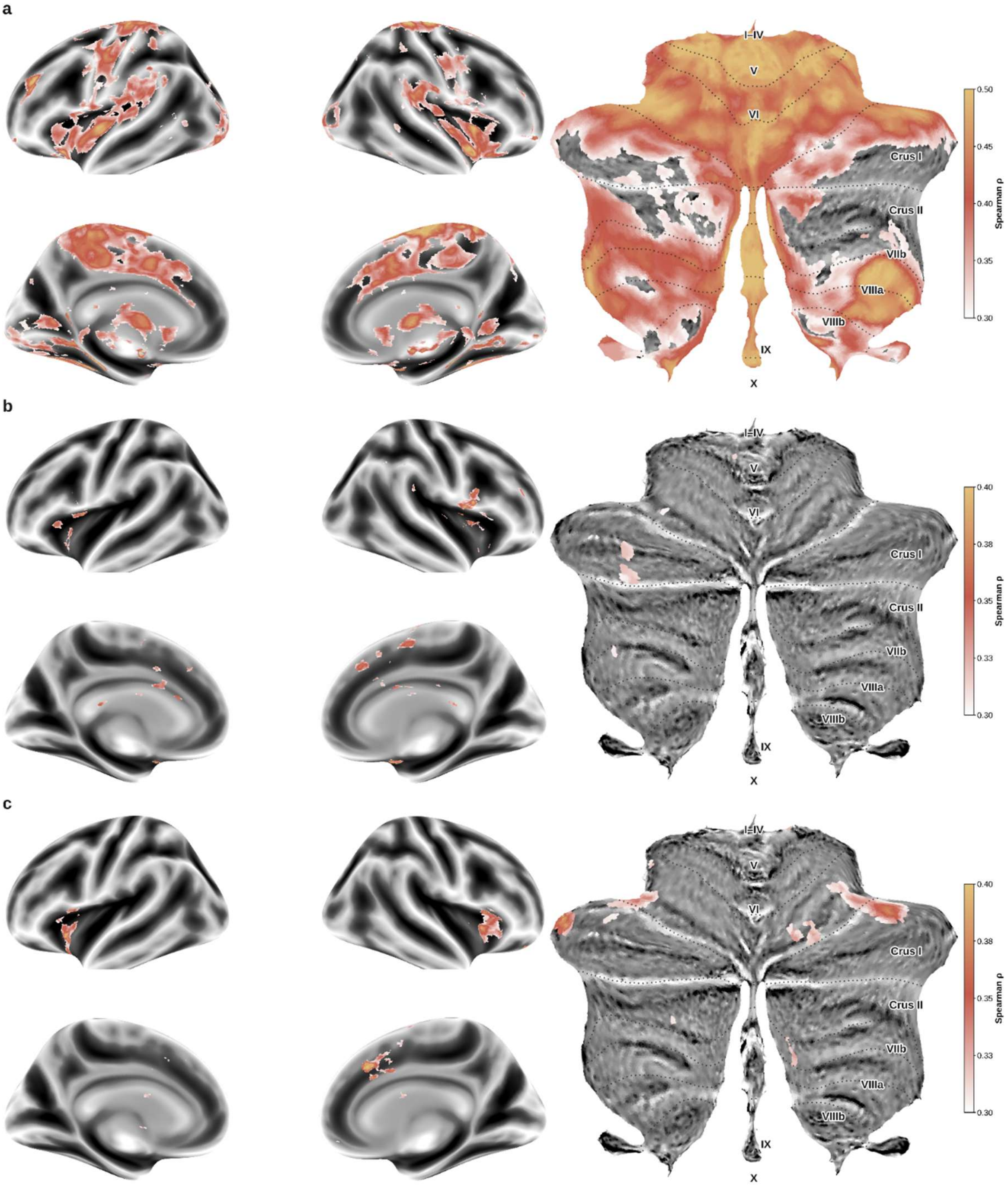


**Fig. S2 | Whole-brain voxelwise associations between pain ratings and BOLD responses.** Cortical surface projections and cerebellar flatmaps show voxelwise Spearman correlations ($\rho$) between participants’ mean pain ratings during **(a)** 48 °C leg, **(b)** 46 °C arm, and **(c)** 46 °C leg stimulation and their corresponding BOLD contrast estimates relative to sensory-matched 40 °C warmth ($n = 101$). Maps display positively associated voxels with $z > 3.1$. Colours indicate $\rho$.

### Supplementary Tables

#### Table S1

| Label Neuromorphometrics | Number of voxels with 4 significant contrasts |
| --- | --- |
| Right Ventral DC | 88 |
| Right SMC supplementary motor cortex | 86 |
| Left Cerebellum Exterior | 84 |
| Brain Stem | 70 |
| Cerebellar Vermal Lobules I-V | 45 |
| Left Ventral DC | 31 |
| Right Thalamus Proper | 29 |
| Right SFG superior frontal gyrus | 21 |
| Left Cerebral White Matter | 16 |
| Left Caudate | 14 |
| Right Cerebellum Exterior | 12 |
| Right MCgG middle cingulate gyrus | 12 |
| Right Cerebral White Matter | 11 |
| Left PoG postcentral gyrus | 9 |
| Left MCgG middle cingulate gyrus | 5 |
| Left Basal Forebrain | 3 |
| Left SMC supplementary motor cortex | 3 |
| Left ACgG anterior cingulate gyrus | 2 |
| Left SFG superior frontal gyrus | 1 |
| Right Putamen | 1 |

#### Table S2

| condition | n subjects | n voxels | peak rho sensory baseline | peak rho implicit baseline | mean delta rho | n voxels with FWE-significant difference |
| --- | --- | --- | --- | --- | --- | --- |
| 48°C arm | 101 | 546263 | 0,663 | 0,662 | -0,009 | 0 |
| 46°C arm | 101 | 546263 | 0,449 | 0,456 | -0,006 | 0 |
| 48°C leg | 101 | 546263 | 0,559 | 0,634 | -0,020 | 0 |
| 46°C leg | 101 | 546263 | 0,428 | 0,422 | -0,006 | 0 |
